# Brain neuroinflammation is associated with a reduction in GABAergic neurons and neuronal hyperactivity in a zebrafish model of sepsis-associated encephalopathy

**DOI:** 10.64898/2026.12.08.772172

**Authors:** Divya Balakrishnan, Michaël Demarque, Jean-Pierre Levraud, Nadia Soussi-Yanicostas, Constantin Yanicostas

## Abstract

Sepsis is a severe, often fatal syndrome which arises as a complication of infections caused by a broad range of pathogens, and encephalopathies are a common comorbidity of it, affecting approximately 30 to 50% of sepsis survivors. This condition, known as sepsis-associated encephalopathy, or SAE, which occurs in the absence of any direct infection of the nervous system, is characterized by vasculature leakage, immunoinflammatory responses of brain tissues, glutamate excitotoxicity, and GABA signalling deficits, leading to oxygen deprivation of neurons, neuronal seizures and death, associated with psychiatric disorders and cognitive impairments. Currently; apart from medicines specifically targeting the pathogen that primarily causes sepsis, no drugs exist to alleviate or at least significantly mitigate the different symptoms of SAE. To fill this gap in knowledge, we describe here a zebrafish model of sepsis/SAE induced by LPS injection. This model displays several features resembling those characteristic of sepsis/SAE; i.e., i) increased expression of inflammatory cytokines *tnfa* and *il1b*, ii) severe vascular disorganisation, with defects in vessel architecture, connectivity and integrity, iii) brain neuroinflammation and “M1-like” activation of brain microglia/macrophages, iv) a decrease in the number of GABAergic neurons in the brain, v) neuronal network hyperexcitation resembling ictal seizure-like events, and vi) impaired visual-motor response.

The zebrafish sepsis/SAE model described here and the different phenotypes induced following LPS injection make this model a simple and versatile tool enabling both mechanistic studies of the pathophysiology of SAE, and phenotype-guided screens to identify molecules to treat or at least alleviate the symptoms of the disease.

## Introduction

Sepsis, formerly known as septicemia, is a very severe syndrome that affects nearly 50 million people worldwide, causing more than 10 million deaths each year (Singer et al., 2016; Rudd et al., 2020; Singer et al., 2026). Sepsis, which can be caused by infections by almost any existing pathogenic agents (bacteria, viruses, fungi or parasites), leads to exacerbated immune and inflammatory responses, known as “cytokine storms”, and provokes the dysfunction of many organs, such as the heart, liver, kidneys or lungs. Many studies have led to the identification of two families of molecules that play a key role in the sepsis process, namely; the Pathogen Associated Molecular Patterns (PAMPs) and Damaged Associated Molecular Patterns (DAMPs) (Cicchinelli et al., 2024; Saavedra-Torres et al., 2025). The former includes molecules released by the causative pathogens, such as bacterial membrane lipopolysaccharides (LPS) or viral DNA/RNA, whilst the latter correspond to intracellular components of host cells which are released following their damage or death, during the course of the disease process (Roh and Sohn, 2018). These two classes of molecules are recognized by the host immune system, leading to its activation (Cicchinelli et al., 2024; Saavedra-Torres et al., 2025; Shimizu, 2024). In addition to the multi-organ dysfunction characteristic of sepsis, 30 to 50% of people who survive the condition develop a long-term neurological disorder, known as SAE (Gofton and Young, 2012; Sonneville et al., 2023; Lu et al., 2023). This neurological condition provokes mental and cognitive dysfunctions; such as, reduced consciousness, intellectual deficits, delirium, and seizures, which can extend beyond the acute phase of the disease, with survivors often experiencing persistent cognitive and neuronal impairments. Moreover, in some cases, structural changes of the brain have been observed, suggesting that SAE induces an accelerated ageing of neuronal networks (Iwashyna et al., 2010; Calsavara et al., 2018; Seidel et al., 2020; Mazeraud et al., 2020). Importantly, SAE is a comorbidity of sepsis that occurs in the absence of any direct infection of brain tissues by the sepsis-causing pathogen. It is primarily the result of damage to the cerebral vasculature and blood-brain barrier (BBB) leading to reduced oxygen supply to neurons, and a massive influx of proinflammatory cytokines, plasma proteins and macrophages (Gofton and Young, 2012; Sonneville et al., 2023). Thus, SAE must be seen as a system-level disorder provoked by dysregulated signalling between the innate immune response, the brain vasculature and brain glial cells, and not a mere consequence of the dysregulation of an isolated inflammatory pathway (Mazeraud et al., 2020; Hong et al., 2023; Li et al., 2025; Zhang et al., 2026). Of particular interest, recent studies have shown that matrix metalloproteases (MMP) activation, astrocyte and microglia activation, and mitochondria-induced endothelial cell apoptosis are causal to BBB leakage and neurocognitive dysfunction (Xin et al., 2025; Wang et al., 2025; Guo et al., 2024; Chung et al., 2023; Zhu et al., 2024).

Despite these advances, our understanding of SAE remains limited, and, due to the lack of validated specific biomarkers, the disease remains poorly diagnosed. More importantly, apart from medicines that alleviate certain symptoms of the disease, such as antipsychotic or antiseizure medicines, no effective therapy has yet been developed to directly treat the main symptoms of the condition (Sonneville et al., 2023; Mazeraud et al., 2020; Hong et al., 2023; Li et al., 2025; Zhang et al., 2026). In particular, so far, most studies focused on selected signalling pathways, cell populations or brain regions (Guo et al., 2024; Chung et al., 2023; Zhu et al., 2024; Q.-R. Wu et al., 2026; F. Wu et al., 2026; Savi et al., 2021), while the global pathophysiology of the disease at the whole organism and/or brain levels has been the subject of only a limited number of studies. Nevertheless, data gained with animal models of sepsis have reported several pathological alterations, including increased inflammatory cytokine production, innate immune-cell activation, oxidative stress, vascular dysfunction, oedema and tissue injuries (Guo et al., 2024; Philip et al., 2017; Ávila-Gómez et al., 2024; Shan et al., 2026; Fujii et al., 2024). More recently, Wu et al. (2026) used a zebrafish sepsis model and showed that endotoxemia induced brain neuroinflammation, BBB disruption, neurotransmitter alterations and behavioural abnormalities.

Among animal models, the zebrafish embryo provides a powerful tool for studying the pathophysiology of sepsis and, in particular, its neurological consequences, i.e., SAE. Indeed, because of its rapid embryonic development, optical transparency, genetic tractability, and the broad repertoire of available tools and transgenic lines expressing cell-specific fluorescent reporter proteins, this model displays many advantages that make it a simple, yet highly versatile tool to investigate the pathophysiology of SAE and characterize the neuronal defects induced. Indeed, from 3 days post-fertilization (dpf) onward, immuno-reactive populations of circulating and tissue-resident macrophages and neutrophils have already colonized multiple peripheral tissues and organs of the embryo (Bohaud et al., 2021; Ketharnathan et al., 2022). In addition, at this stage, primitive macrophages have also colonized the brain and differentiated into immuno-competent microglial cells (Xu et al., 2016; Yu et al., 2024), thus allowing neuroimmune activation and its consequences to be examined *in vivo,* and at both cellular and whole-body levels, from 3 dpf onwards (Savi et al., 2021).

Here, we described a zebrafish model of SAE relying upon sterile LPS injection into the caudal vein of 3 dpf embryos, and characterized a set of the defects induced at 5 dpf; i.e., 2 days post-injection (dpi) using live imaging of transgenic embryos expressing different cell-specific fluorescent marker proteins, qRT-PCR analysis of the expression of cytokine encoding RNAs, calcium imaging of brain neuron activity, and behavioural analysis. Our data showed that endotoxemia provoked: i) a complete redistribution of neutrophils all along the larvae, close and far the injection site; ii) an overexpression of the inflammatory cytokine *tnfa* RNA; iii) a disorganization of the architecture of the vascular system combined with an alteration in the morphology of the vessels; iv) an activation of circulating and tissue-resident macrophages, including brain macrophages/microglia, which will be referred to below as μglia /MF, combined with an increased number of these cells that express high levels of the gene encoding the pro-inflammatory cytokine *il1b*; v) a decrease in the number of GABAergic neurons associated with a reduction in brain size; vi) an increase in brain neuron network activity, with numerous events resembling ictal seizure-like events, and vii) a severe deficit in motor activity.

Together, these findings make this zebrafish model a versatile *in vivo* framework, enabling to investigate the interactions between the response of the innate immune system and the functioning of brain neuronal networks, and providing a simple and versatile tool for identifying medicines that alleviate the symptoms of SAE, or, even, cure them.

## Results

### 1. Endotoxemia induces neutrophil redistribution and clustering, and *tnfa* overexpression

We used LPS injection into the caudal vein of 3 dpf embryos to establish a zebrafish sepsis/SAE model (Shan et al., 2026; Fujii et al., 2024), and characterized the induced phenotypes at 5 dpf; i.e., at 2 dpi (Supplementary Figure 1).

As a first attempt to verify that our protocol induced an immune response in LPS-injected individuals, we analysed the distribution of neutrophils using Tg[*mpx*: GFP] transgenic embryos, which specifically express a GFP reporter protein in all neutrophils, allowing their visualization *in vivo,* at the whole-embryo level (Renshaw et al., 2006). As previously described (Renshaw et al., 2006), in Tg[*mpx*: GFP] not- and vehicle-injected individuals, we observed neutrophils distributed all along the body of the larvae, with specific accumulations within the dorsal vasculature (DV) and caudal haematopoietic tissue (CHT) (Figure 1A). In contrast, we observed a marked redistribution of neutrophils in Tg[*mpx*: GFP] LPS-injected individuals when compared to that in not- and vehicle-injected controls, with a significant decrease in the number of these cells in the CHT (59.80 ± 1.44 vs 75.87 ± 1.21 and 72.07 ± 1.03, p < 0.0001 and 0.0005, respectively), associated with a significant rises in the number of these cells, close to the injection site; i.e., in the tail region (43.13 ± 2.02 vs 11.00 ± 0.58 and 11.40 ± 0.54, respectively, p < 0.0001 for both comparisons), but also, in the head (30.40 ± 1.04 vs 11.27 ± 0.66 and 10.80 ± 0.56, respectively, p < 0.0001 for both comparisons) (Figure 1A and B). In addition, we observed a clustering of these cells in the tail region in endotoxemia-challenged embryos (Figure 1C). Altogether, these data suggested that LPS-injection induces the activation of neutrophils, not only locally but also throughout the body of larvae, suggesting systemic immune response (Paredes-Zúñiga et al., 2017).

**Figure 1.**
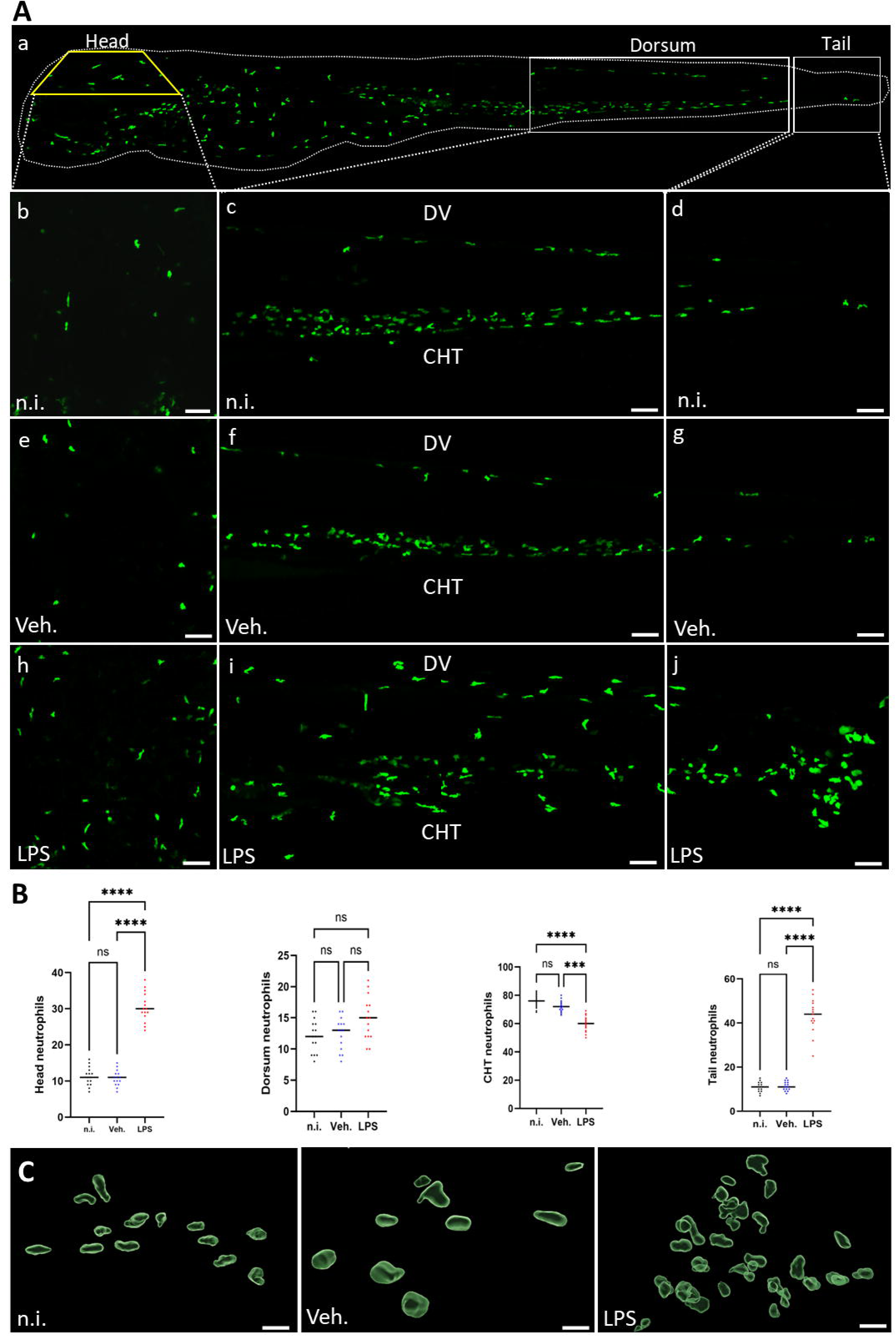
Redistribution of neutrophils in 5 dpf Tg[*mpx*: GFP] LPS-injected embryos. (**A**) Longitudinal (**a**, **c**, **d**, **f**, **g**, **i**, and **j**) and coronal (**b**, **e**, and **h**) confocal sections of not- (n.i.), vehicle- (Veh), and LPS-injected (LPS) individuals and highlights of the head (**b**, **e**, and **h**), dorsal vasculature (DV) and caudal hematopoietic tissue (CHT) (**c**, **f**, and **i**), and tail region (**d**, **g**, and **j**). (**B**) Quantification of the number of neutrophils in the head, dorsum, CHT, and tail regions. N = 15 for each cohort. All statistical analyses were performed using the Kruskal–Wallis test followed by Dunn’s multiple-comparisons test. ****, p < 0.0001; ***, p < 0.001. (**C**) 3D image reconstructions showing the morphology and distribution of neutrophils in control and LPS-injected individuals, and their clustering in the tail region in the latter. Scale bars = 20 µm in **A,** and 50 µm in **C**.

To independently assess whether LPS-injection induced a significant inflammatory response, we analysed the expression of a selected set of genes encoding some of the major inflammatory (*tnfa*, *il1b*, *il6*, and *cxcl8a*) and regulatory cytokines (*il10, tgfb3,* and *il4)* by qRT-PCR analysis of whole-body RNA extracts of 5 dpf, not-, vehicle- and LPS-injected embryos. Data showed that LPS-injection induced a markedly increased expression of *tnfa* when compared to that detected in not- and vehicle-injected controls (2.035 ± 0.253 vs 1.014 ± 0.033 and 1.003 ± 0.029, p < 0.0005 and 0.005, respectively) (Figure 2A). In contrast, no significant differences were detected in the expression levels of the RNAs encoding the other cytokines analysed. Furthermore, hierarchical clustering using the Heatmapper2 software (Kernick et al., 2025) confirmed that, at 2 dpi, at least, endotoxemia primarily induced a selective transcriptional response, which is dominated by the upregulation of the *tnfa* gene, and not a broad activation of a large set of genes encoding inflammatory and/or regulatory cytokines (Figure 2B).

**Figure 2.**
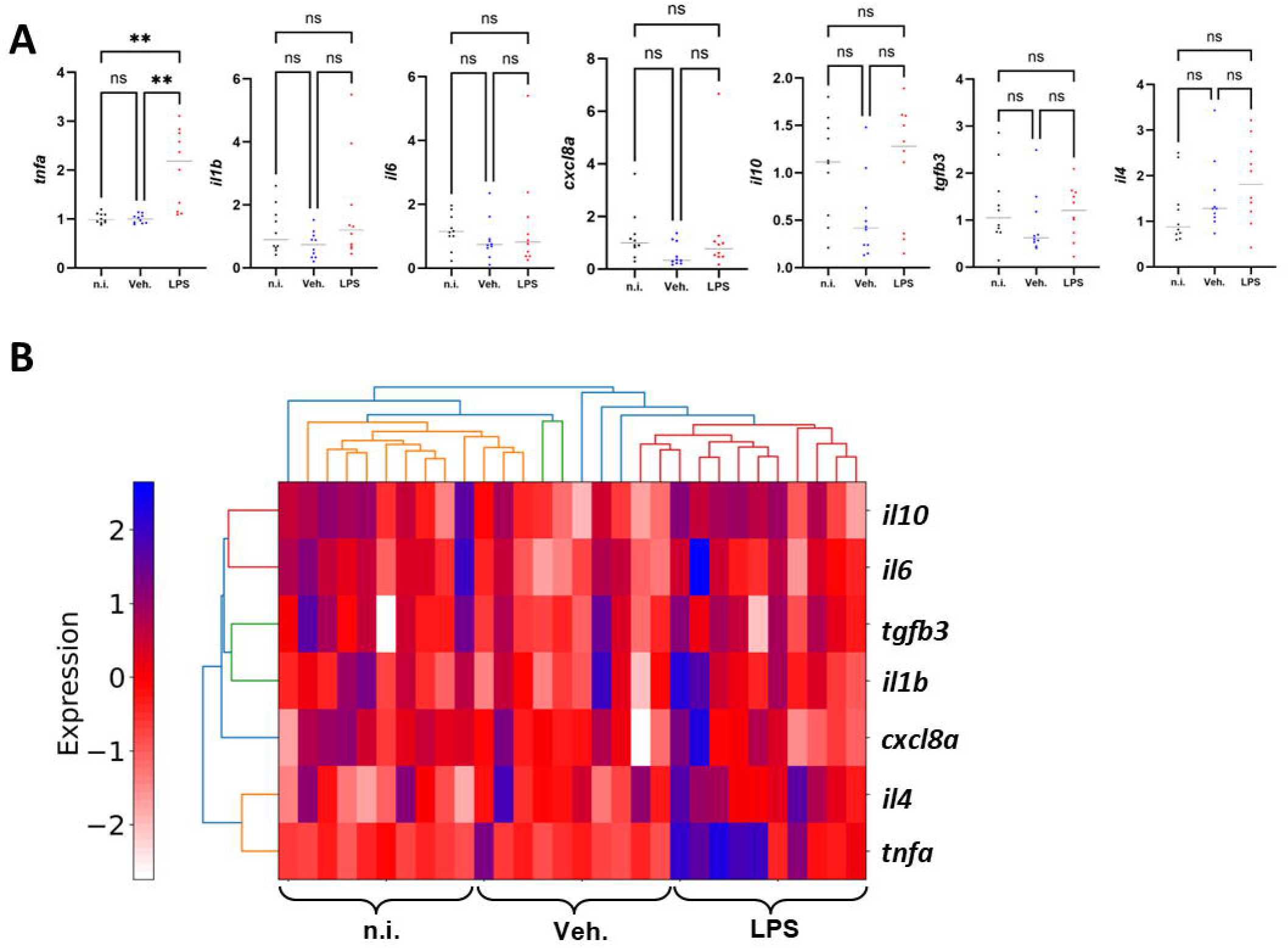
Expression pattern of inflammatory and regulatory cytokine-encoding genes in 5 dpf LPS-injected embryos. (**A**) qRT-PCR analysis of the expression levels of inflammatory (*tnfa*, *il1b*, *il6*, and *cxcl8a*) and regulatory (*il10*, *tgfb3*, and *il4*) cytokine-encoding genes in whole-body RNA extracts from not- (n.i.), vehicle- (Veh.), and LPS-injected (LPS) embryos. N = 10 biological samples, (n = 3) were performed. All statistical analyses were performed using the Kruskal–Wallis test followed by Dunn’s multiple-comparisons test. **, p < 0.01. (**B**) Heatmap generated using Heatmapper2 software, showing the expression profiles of the seven cytokine-encoding genes analyzed in not-, vehicle-, and LPS-injected embryos.

### 2. Systemic endotoxemia alters blood vessel architecture and connectivity, and induces macrophage differentiation toward an activated “M1-like” phenotype

In an attempt to further characterize the phenotypes induced following LPS injection and because vascular defects are key elements in the pathophysiology of SAE, we took advantage of double transgenic Tg[*mpeg1*: mCherryF; *fli1a*: GFP] embryos that express two *in vivo* marker proteins, specifically accumulated at the macrophage membrane and vascular endothelial cells, respectively (Ellett et al., 2011; Lawson and Weinstein, 2002), to analyse the organization of the whole-body vasculature, together with the distribution and phenotypes of macrophages (Figure 3).

**Figure 3.**
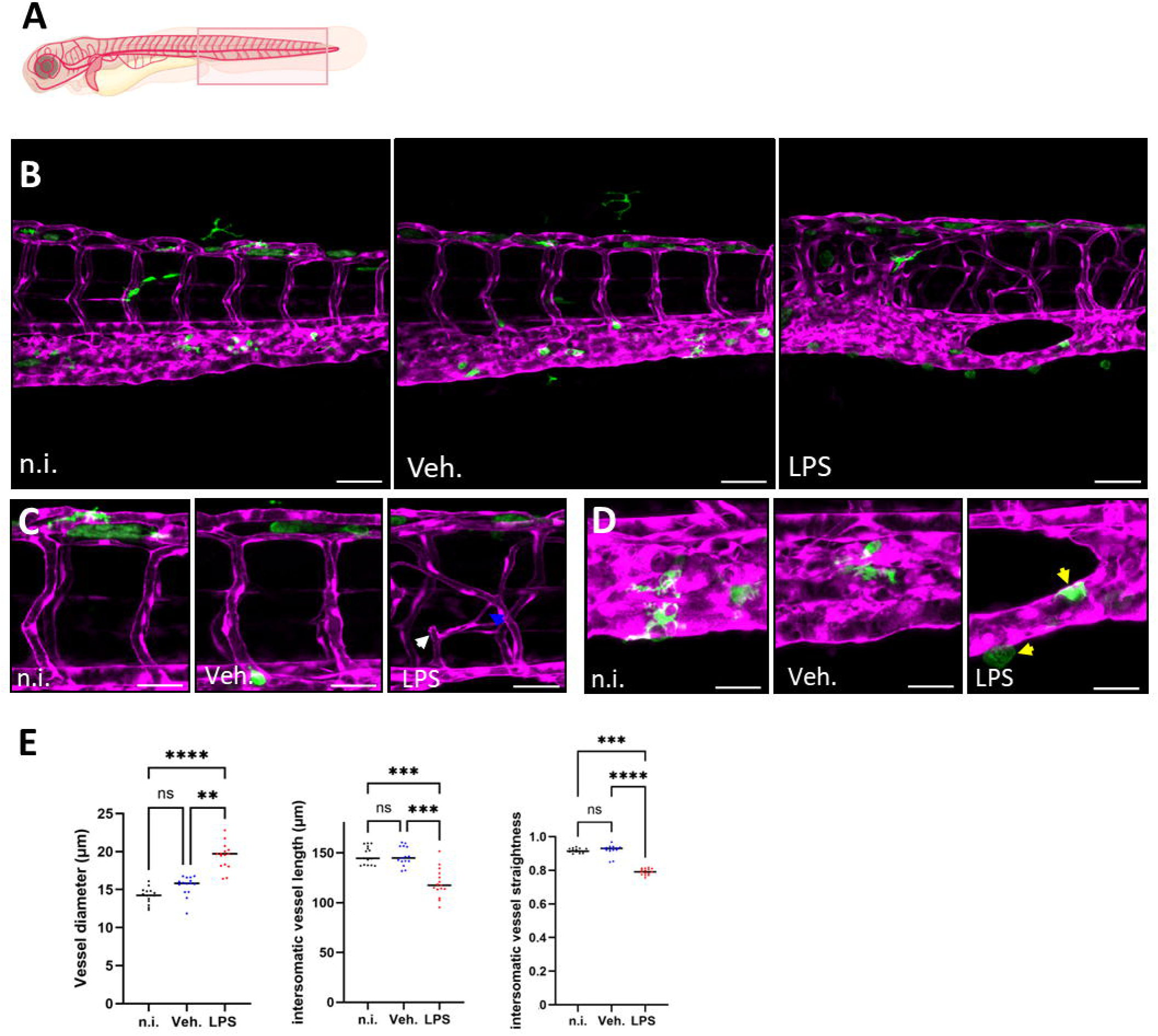
Vasculature disorganization and macrophages morphological changes in 5 dpf Tg[*mpeg1*: mCherryF; *fli1a*: GFP] LPS-injected embryos. (**A**) Schematic representation of the zebrafish embryo, indicating the region of interest highlighted in **B** and **D**. (**B**) Longitudinal confocal sections showing the body vasculature (magenta) and the morphology of circulating and tissue-resident macrophages (green) in not- (n.i.), vehicle- (Veh.) and LPS-injected (LPS) embryos. (**C**) and (**D**) Higher-magnification of the vascular architecture (**C**) and morphology of tissue-resident and circulating macrophages (**D**), in not- (n.i.), vehicle- (Veh.) and LPS-injected (LPS) individuals. (**E**) Morphometric analysis of vessel diameter, length and straightness in not-, vehicle-, and LPS-injected embryos. N = 15; (n = 3). All statistical analyses were performed using the Kruskal–Wallis test followed by Dunn’s multiple-comparisons test. ****, p < 0.0001; ***, p < 0.001; **, p < 0.01. Scale bars = 20 µm in **B**, and 60 µm in **D**.

Confocal imaging of Tg[*mpeg1*: mCherryF; *fli1a*: GFP] not- and vehicle-injected controls first revealed the characteristic regular organization of the vascular network, which is linearly organized along the dorsal and caudal longitudinal vessels, and connected by regularly spaced orthogonal intersomitic vessels (Figure 3A and C). In contrast, in LPS-injected individuals, we observed a complete disorganization of the whole-body vasculature, including the dorsal and caudal vessels, as well as the orthogonal intersomitic oness (Figure 3B and C). In particular, when compared to that observed in not- and vehicle-injected controls, we observed a significant increase in the diameter of intersomitic vessels (19.41 ± 0.45 µm vs 14.20 ± 0.27 and 15.53 ± 0.34 µm, p < 0.0001 and 0.005, respectively), combined with a decrease in their straightness (0.792 ± 0.005 vs 0.917 ± 0.003 and 0.921 ± 0.008, p < 0.0001 and 0.0001, respectively) and length (119.63 ± 3.77 µm vs 147.42 ± 2.34 and 146.35 ± 2.45 µm, p < 0.0001 and 0.0005, respectively) (Figure 3E). In addition, confocal imaging of the cerebral vasculature in LPS-injected Tg[*fli1a*: GFP] individuals showed that endotoxemia also provoked a severe disruption of the architecture of the cerebral vasculature (Supplementary Figure S2).

Thanks to the Tg[*mpeg1*: mcherryF] transgene, although we observed in both controls few *mpeg1^+^* cells located outside blood vessels, identifying them as tissue-resident macrophages, most of them were located within vessels, thus corresponding to circulating ones. Moreover, these cells displayed a highly ramified morphology, a morphological feature characteristic of “resting” “M0-like” macrophages (Nguyen-Chi et al., 2015) (Figures 3B - D). In contrast, in LPS-injected individuals, we observed a significant change in the morphology of these cells, which showed a rounded and almost unbranched morphology, a characteristic feature of “M1-like” activated macrophages. Moreover, some of them appeared closely associated with the inner membrane of vessels (Figure 3B - D).

Altogether, these data showed that endotoxemia induced a marked disorganisation of the architecture and connectivity of the whole-body vasculature, including that of the brain, combined with a change in the morphology of macrophages, which transition from a branched phenotype to an amoeboid appearance, suggesting their differentiation into a “M1-like” immune-activated phenotype.

### 3. Systemic endotoxemia induces brain inflammation and microglial activation

Given that LPS injection induced significant systemic immune and inflammatory response and a severe disorganization of the brain vasculature, we next checked whether it also provoked an immuno-inflammatory response of brain tissues, a key feature in the pathophysiology of SAE (Guo et al., 2024, Tan et al., 2026). To address this issue, we first used double transgenic Tg[*mfap4:* mCherry; *il1b:* GFP] embryos, which specifically express fluorescent marker proteins in µglia/MF, and *il1b*-expressing cells, respectively (Barber et al., 2016; Wiles et al., 2009; MacRae and Peterson, 2015).

Data first revealed that LPS-injection induced a moderate, albeit statistically significant increase in the number of µglia/MF when compared to that seen in not- and vehicle-injected controls (36.27 ± 0.77 vs 28.00 ± 0.91 and 28.67 ± 1.14, p < 0.0001 and 0.0005, respectively) (Figure 4A - C). More importantly, in LPS-injected individuals, we observed an increase in the number of these cells which also express high levels of the *il1b* reporter transgene, when compared to that detected in not- and vehicle-injected embryos (27.20 ± 1.46 vs 5.60 ± 0.74 and 5.53 ± 0.89, p < 0.0001 for both comparisons) (Figure 4B and C).

**Figure 4.**
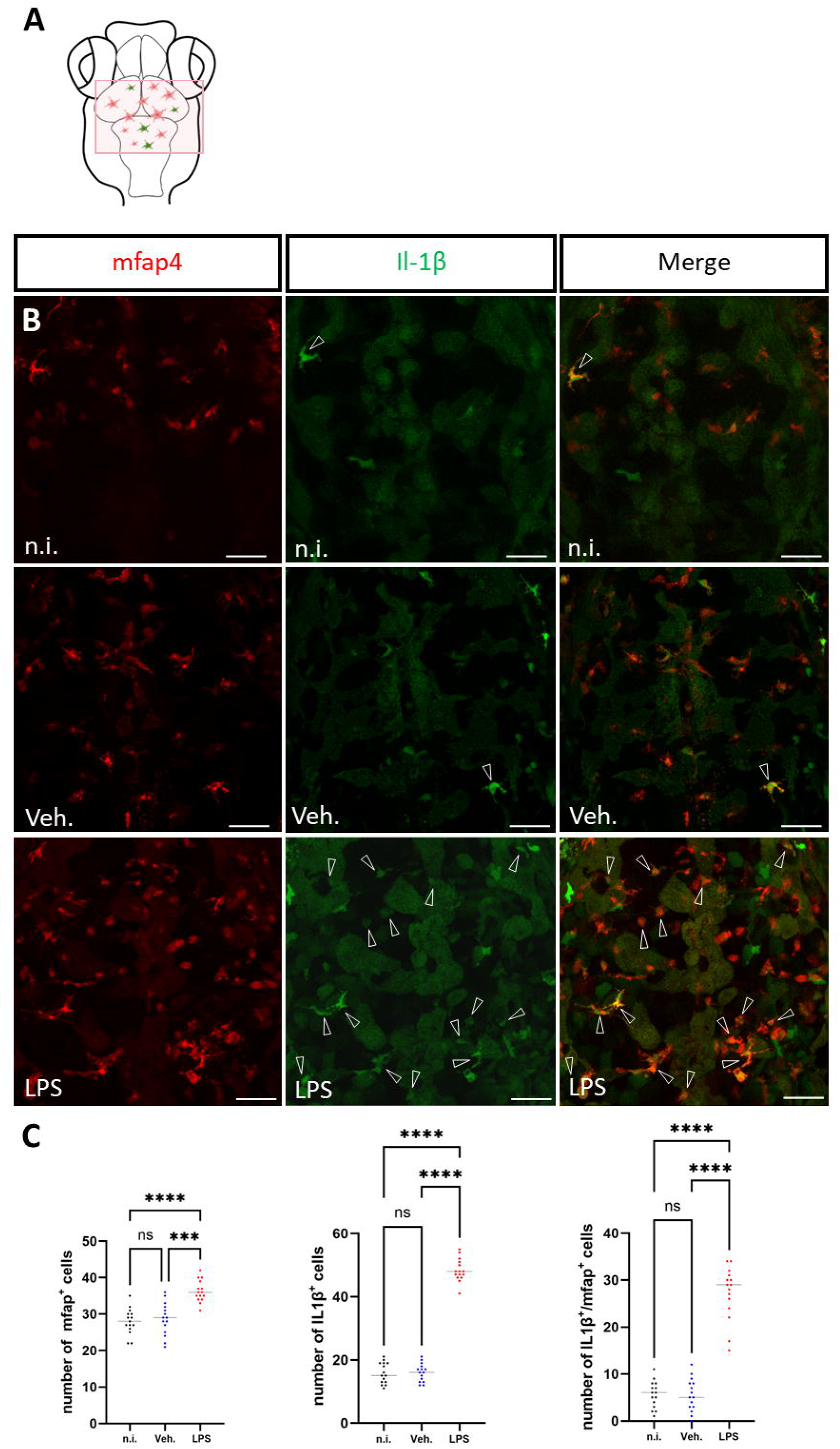
Increase in the number of µglia/MFs and those expressing *il1b* in the brain of 5 dpf Tg[*mfap4:* mCherry; *il1b: GFP*] LPS-injected embryos. (**A** and **B**) Distribution of *mfap4^+^* µglia/MF and *il1b*-expressing cells in not- (n.i.), vehicle- (Veh.), and LPS-injected (LPS) embryos. Arrowheads point to double positive *mfap4^+^*/*il1b^+^* cells. (**C**) Quantification of the numbers of *mfap4*⁺*, il1b^+^*, and double-positive *mfap4*⁺*/il1b^+^* µglia/MFs in not-, vehicle-, and LPS-injected embryos. N = 15 per group. All statistical analyses were performed using the Kruskal–Wallis test followed by Dunn’s multiple-comparisons test. ****, p < 0.0001; ***, p < 0.001. Scale bar = 20 µm.

To further confirm that endotoxemia induced the neuroinflammation of brain tissues, we used the transgenic Tg[*mpeg1:* mCherryF] line, which specifically expresses an *in vivo* reporter protein accumulated at the membrane of all macrophage populations, including brain µglia/MF (Ellett et al., 2011), and analysed by confocal imaging and 3D image analysis with the Imaris software (Lind-Holm Mogensen et al., 2024), the morphology of these cells, a relevant and sensitive proxy of their activation state in zebrafish embryos (Brenet et al., 2024). In good agreement with the increased number of *mfap4^+^* cells observed in LPS-injected individuals, we observed a similar rise in the number of *mpeg1^+^* µglia/MF in endotoxemia-challenged embryos when compared to that detected in not- and vehicle injected controls (47.87 ± 7.89 vs 31.47 ± 4.98 and 32.20 ± 5.09, p < 0.0001 for both comparisons) (Figure 5B - D). Moreover, as previously described, in not- and vehicle-injected controls, µglia/MF displayed the highly branched architecture characteristic of “resting” “M0-type” µglia/MF; i.e., a small cell body and a highly ramified morphology with cells comprising several elongated and arborized cellular processes (Figure 5B and C). In contrast, in LPS-injected embryos, µglia/MF displayed a markedly reduced number of cellular processes when compared to that seen in not- and vehicle-injected individuals (5.13 ± 0.28 vs 6.24 ± 0.24 and 6.20 ± 0.23, p < 0.05 for both comparisons), which were, moreover, shorter (41.58 ± 2.07 µm vs 124.10 ± 4.17 µm and 109.96 ± 5.97 µm, p < 0.0001 for both comparisons). In addition, these cells displayed a more rounded “amoeboid” morphology in LPS challenged individuals when compared to that in not- and vehicle-injected controls (0.708 ± 0.008 vs 0.598 ± 0.014 and 0.607 ± 0.009, p < 0.0001 for both comparisons) (Figure 5C and D). Together, these data provided additional evidence that endotoxemia caused not only a systemic immuno-inflammatory reaction, but also a similar response of brain tissues.

**Figure 5.**
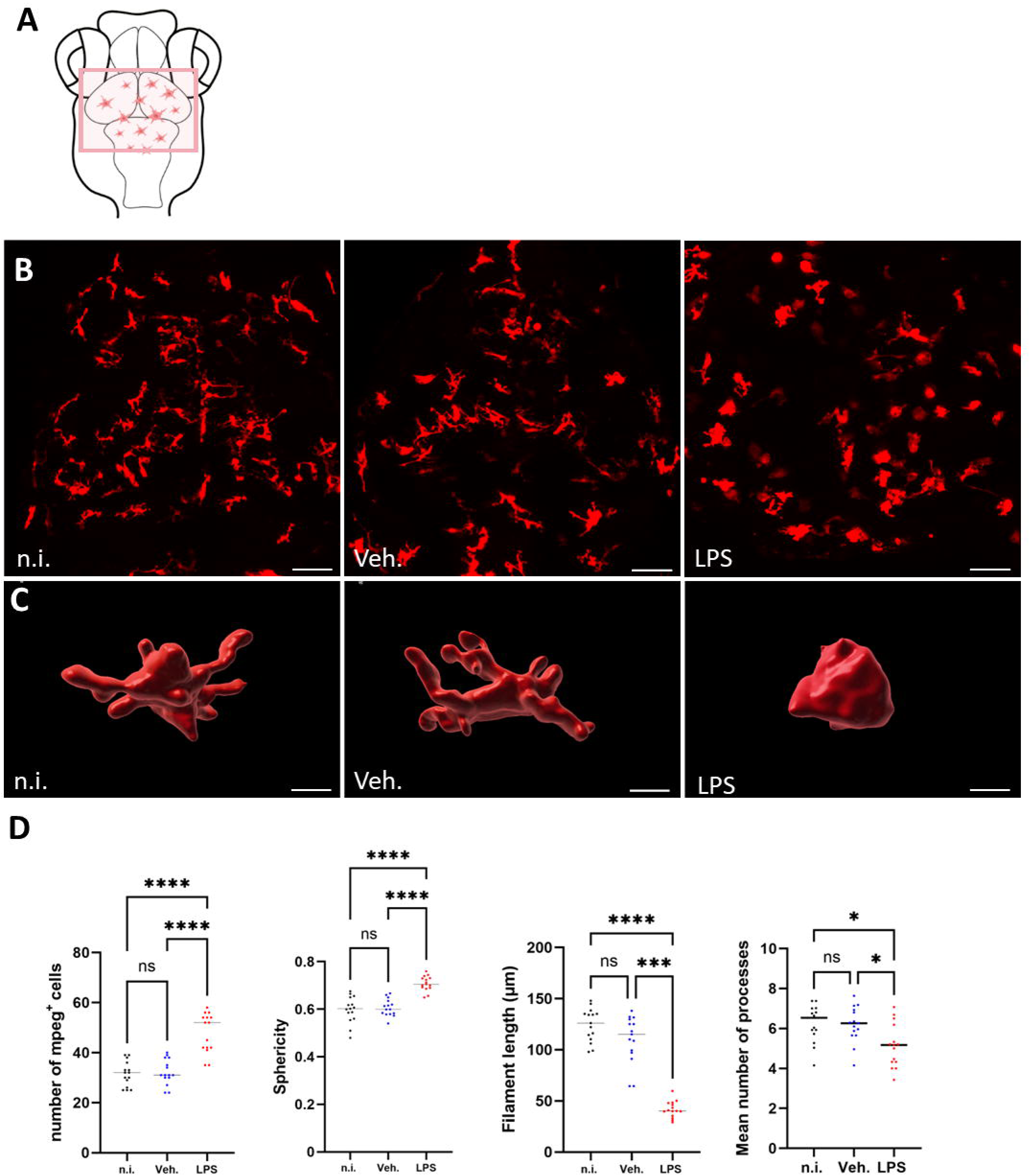
Morphological changes of µglia/MFs in the brain of 5 dpf Tg[*mpeg1*: mCherryF] LPS-injected embryos. (**A** and **B**) Coronal sections of the brain of not- (n.i.), vehicle- (Veh), and LPS-injected (LPS) individuals, showing the overall morphology of *mpeg1^+^* µglia/MFs. (**C**) 3D Imaris image reconstruction showing the morphology of µglia/MFs in not- (n.i.), vehicle-, and LPS-injected (LPS) individuals. (**D**) Quantification of the number, sphericity, mean filament length and mean number of processes of µglia/MFs in not- (n.i.), vehicle-, and LPS-injected (LPS) individuals. N = 15; (n = 3), for each cohort. All statistical analyses were performed using the Kruskal–Wallis test followed by Dunn’s multiple-comparisons test. ****, p < 0.0001; ***, p < 0.001. Scale bars = 20 µm in **B**, and 50 µm in **C**.

### 4. Endotoxemia caused a significant decrease in the number of GABAergic brain neurons

It is known that SAE is characterized by severe dysfunctions of brain neuronal networks, including glutamate excitotoxicity and altered GABA signalling (Gao et al., 2024, Zhou et al., 2024, Xiao et al., 2025). In addition, because we previously observed a relationship between the hyperactivity of brain neuronal networks and neuroinflammation of brain tissues, associated with a decrease in the number of inhibitory GABAergic neurons (Brenet et al., 2019), we next investigated whether endotoxemia also affected GABAergic neurons. To visualize *in vivo* both the excitatory glutamatergic and inhibitory GABAergic neurons in the brain, we took advantage of the double transgenic Tg[*V-Glut2a*: DsRed; *Gad1b*: GFP] line, which specifically expresses two *in vivo* marker proteins in these neuronal populations (Satou et al., 2013).

Confocal coronal imaging first revealed a statistically significant decrease in the total number of glutamatergic and GABAergic neurons in the brains of endotoxemia-challenged individuals when compared to that seen in not- and vehicle-injected controls (3547.07 ± 66.83 vs 4295.67 ± 89.82, and 4225.80 ± 89.95, respectively, p < 0.0001 for both comparisons) (Figure 6A and B). Importantly, whilst, as previously described (Brenet et al., 2019), the relative proportion of inhibitory *Gad1b*⁺ neurons was roughly similar to that of *V-Glut2a^+^* ones, the former representing 47.96 ± 0.32% and 47.32 ± 0.61% of both these populations of neurons taken together, in not- and vehicle-injected controls, respectively (Figure 6B), in LPS-injected individuals, we observed a marked decrease in the number of GABAergic (1506 ± 43.09 vs 2074 ± 56.77 and 201 ± 55.94, p > 0.005 for both comparisons), but not glutamatergic neurons (2042 ± 37.30 vs 2215 ± 55.20 and 2211 ± 45.41, p > 0.9999 for both comparisons), and, thus, a reduction in the proportion of GABAergic neurons relative to the total number of these two populations of neurons (43.01 ± 0.84% vs 47.96 ± 0.32% and 47.22 ± 0.61%, respectively, p < 0.001 in both cases) (Figure 6B). Last, morphometric analysis of the size of the brain revealed a marked decrease in the projected surface area of the brain in LPS-injected individuals when compared to that observed in not- and vehicle-injected controls (80,732 ± 1,063 µm² vs. 105,098 ± 1,105 µm² and 107,259 ± 1,020 µm^2^, respectively; p < 0.0001 for both comparisons) (Figure 6C).

**Figure 6.**
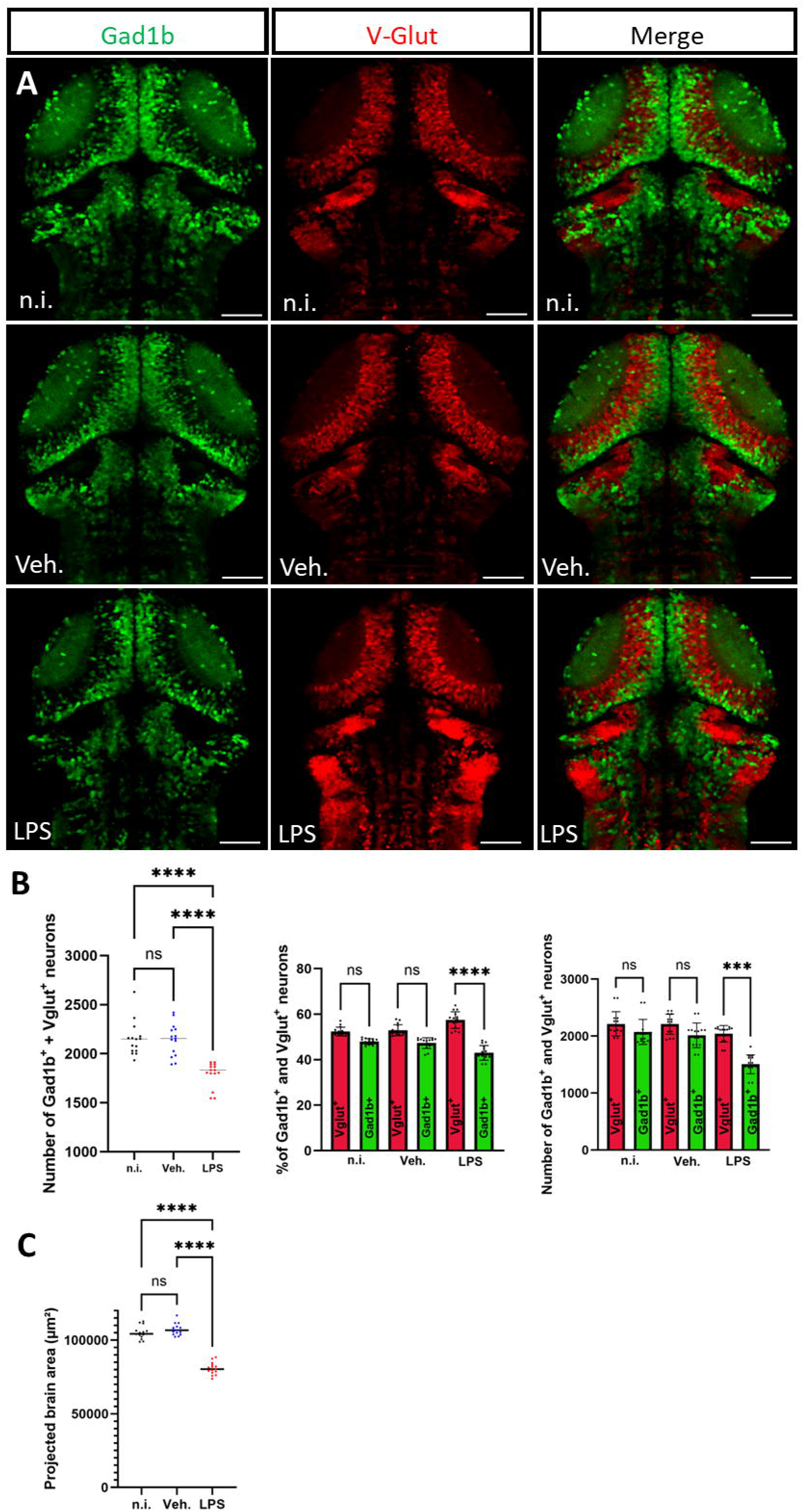
Decreased in the number of inhibitory GABAergic neurons in 5 dpf Tg[*V-Glut2a*: DsRed; *Gad1b*: GFP] LPS-injected embryos. (**A**) Coronal section of the brain of not- (n.i.), vehicle- (Veh), and LPS-injected (LPS), embryos, showing the distribution of glutamatergic (*VGlu2at^+^*, in red) and GABAergic (*Gadb1^+^*, in green), neurons in the optic tectum and cerebellum. (**B**) Quantification of the total number of *Gad1b^+^* + *Vglut2a^+^* cells, and that of *Gad1b^+^* and *Vglut2a^+^* neurons, alone, and their respective proportions, in both controls (n.i. and Veh) and LPS-injected individuals (LPS). (**C**) Estimation of the surface area of the brain in both controls and LPS-injected individuals measured as 2D projected areas using the Fuji (ImageJ) software and reported in µm^2^. N = 15; (n = 3) for each cohort. All statistical analyses were performed using the Kruskal–Wallis test followed by Dunn’s multiple-comparisons test. ****, p < 0.0001; ***, p < 0.01. Scale bar = 20 µm.

Together, these findings revealed a marked decrease in the number of GABAergic neurons in LPS-injected individuals, suggesting a decrease in inhibitory GABA signalling.

### 5. Endotoxemia increases the activation of brain neuronal networks

In order to determine whether the decreased number of GABAergic neurons observed in the brain of LPS-injected individuals causes a change in the activity of the cerebral neural networks, we monitored the frequency and intensity of calcium uptake events (CUEs), which are a relevant and sensitive proxy of the activity of these neuronal networks (Brenet et al., 2020), using the transgenic Tg[*HuC*: GCaMP5G] line, which expresses a Calcium-depend protein marker allowing *in vivo* visualisation of CUEs (Brenet et al., 2020).

In not- and vehicle-injected embryos, we observed several “high intensity” CUEs, which were defined by a ΔF/F_0_, > 0.04 (Brenet et al., 2020), scattered over 15-minute recording periods, likely reflecting the physiological activity of brain neuronal networks (Figure 7A). In contrast, in LPS-injected embryos, we observed a marked increase in the number of these “high intensity” CUEs (22.89 ± 1.94 vs 6.83 ± 1.06 and 5.72 ± 1.03, p < 0.0001 for both comparisons) (Figure 7A - D), with events lasting from few seconds to 1 minute, approximately (Figure 7B and Supplementary Movie S1). Interestingly, in LPS-injected embryos, CUEs appeared to spread in a dynamic manner from one brain region to another, resembling CUEs reflecting ictal seizure-like events observed in a zebrafish model of epileptic encephalopathy (Figure 7B and Supplementary Movie S1) (Brenet et al., 2020).

**Figure 7.**
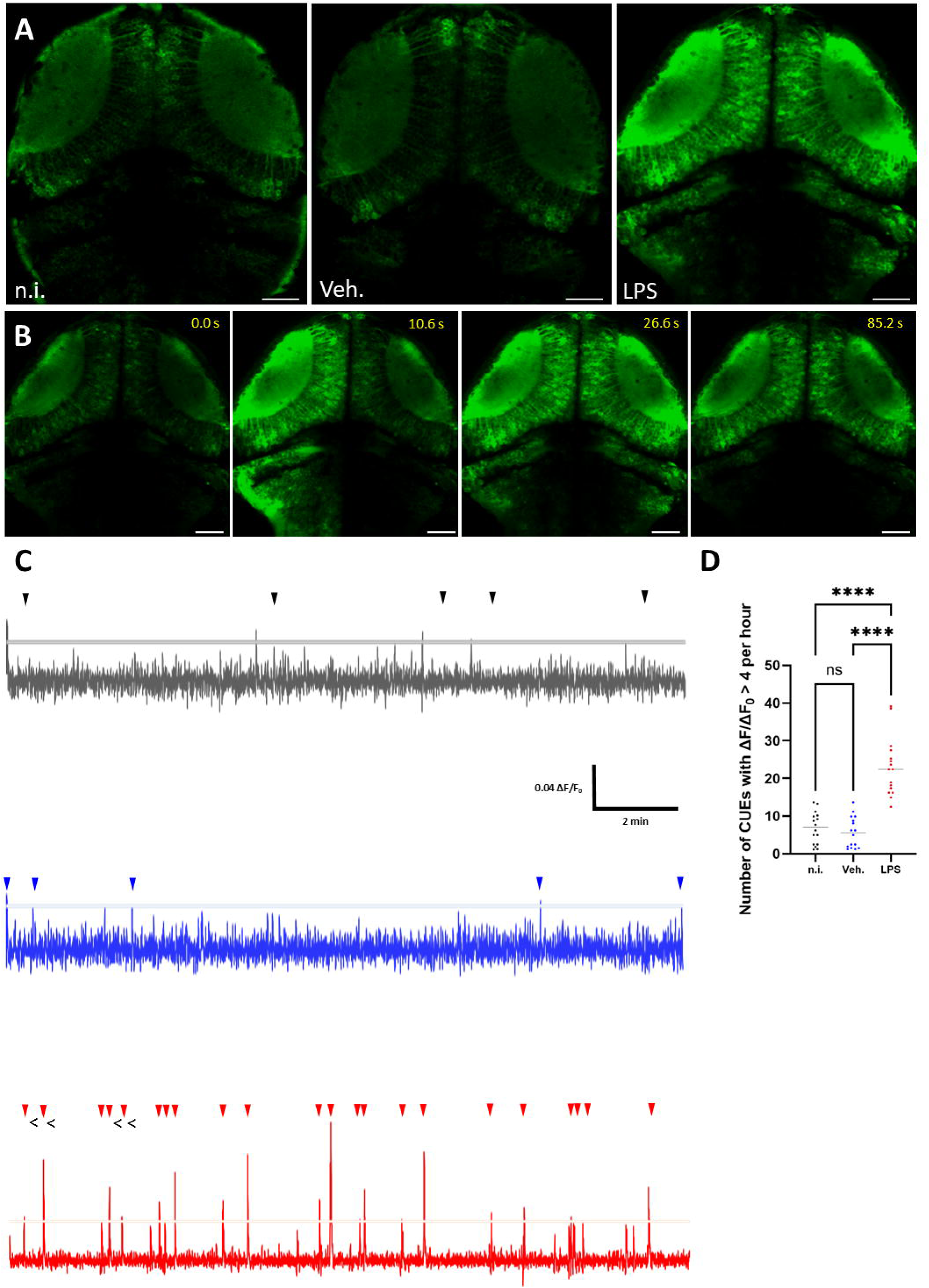
Increased in the number of high intensity CUEs in 5 dpf Tg[*HuC*: GCaMP5G] LPS-injected embryos. (**A**) Coronal calcium imaging section showing the baseline neuronal activity, in not- (n.i.) and vehicle-injected (Veh) embryos, and the increased number of high intensity CUEs (defined by a ΔF/F_0_ >0.04) in LPS-injected individuals. (**B**) Time-lapse confocal calcium imaging of a representative 85.2 seconds high-intensity CUE in a LPS-injected embryo. (**C**) Examples of CUE traces recorded over 15 - minute periods, in the optic tectum and cerebellum, of 5 dpf not (n.i.) (black), Vehicle- (Veh) (blue), and LPS-injected (LPS) individuals (red). CUEs showing a ΔF/F_0_ > 0.04 (indicated by horizontal lines) are indicated by arrowheads. (**D**) Quantification of the number of CUEs showing a ΔF/F_0_ > 0.04, recorded over 15-minute periods in both control (n.i. and veh.) and LPS-injected (LPS) individuals. N = 15 for each cohort; (n = 3). All statistical analyses were performed using the Kruskal–Wallis test followed by Dunn’s multiple-comparisons test. ****, p < 0.0001. Scale bars = 20 µm in **A** and **B**.

These data strongly suggested that endotoxemia not only reduced inhibitory GABA signalling, but also provoked an increased in the number of high-intensity CUEs, reflecting an increased activity of brain neuronal networks, resembling ictal seizures.

### 6. Endotoxemia impairs the Visual motor response (VMR)

Last, as SAE is also characterized by neuromotor deficits, such as tremor, impaired coordination, muscle weakness, abnormal reflexes, or gait disturbance (Mazeraud et al., 2020), we checked whether endotoxemia and the neural deficits it induced also provoked neuro-behavioural deficits in LPS-injected individuals. To test this hypothesis, we took advantage of the visual motor response (VMR) assay, a sensitive and relevant neuro-behavioural test, which is based on the stereotyped locomotor response of zebrafish embryos when submitted to an alternation of abrupt light and dark transitions, and provides a sensible and well-established proxy of the proper functioning of the visual-sensorimotor networks (Emran et al., 2008; Burgess and Granato, 2007).

As previously described (Burgess and Granato, 2007), during an alternance of two subsequent 20-minute light and 10-minute dark phases, not- and vehicle-injected controls display a reproducible pattern of movements, which is characterized by a medium intensity mobile phase, during the first light period (L1), followed by a marked increase in their locomotor activity during the following dark phase (D1), then, a reduced motility along the second light-phase (L2), and, again, a high motile activity during the second dark phase (D2) (Figure 8A - C). In contrast, LPS-injected individuals displayed a markedly altered response to the VMR assay compared to that seen in both controls. First, during the 60-minute long VMR test, endotoxemia-challenged individuals moved over shorter distances when compared to those travelled by not- and vehicle-injected controls (250.92 ± 24.13 vs 324.76 ± 30.23 and 369.94 ± 32.60, respectively, p > 0.05 for both comparisons) (Figure 8B and C). More importantly, detailed analysis of the movement of these embryos during the four phases of the VMR test revealed that the reduced distance travelled by endotoxemia-challenged individuals was associated with a marked deficit in their movements all along the two light and dark phases, when compared to those of not- and vehicle-injected controls; i.e., during L1 (3.19 ± 0.78 vs 34.44 ± 5.01 and 34.21 ± 3.84, respectively, p < 0.0001 for both comparisons), D1 (25.59 ± 5.28 vs 71.62 ± 5.79 and 71.27 ± 3.82, respectively, p < 0.0001 for both comparisons), L2 (6.15 ± 1.75 vs 17.36 ± 2.99 and 18.09 ± 2.66, respectively, p < 0.0001 for both comparisons), and D2 phases (26.85 ± 5.07 vs 65.99 ± 5.41 and 58.52 ± 4.48, respectively, p < 0.0001 for both comparisons respectively) (Figure 8B and C).

**Figure 8.**
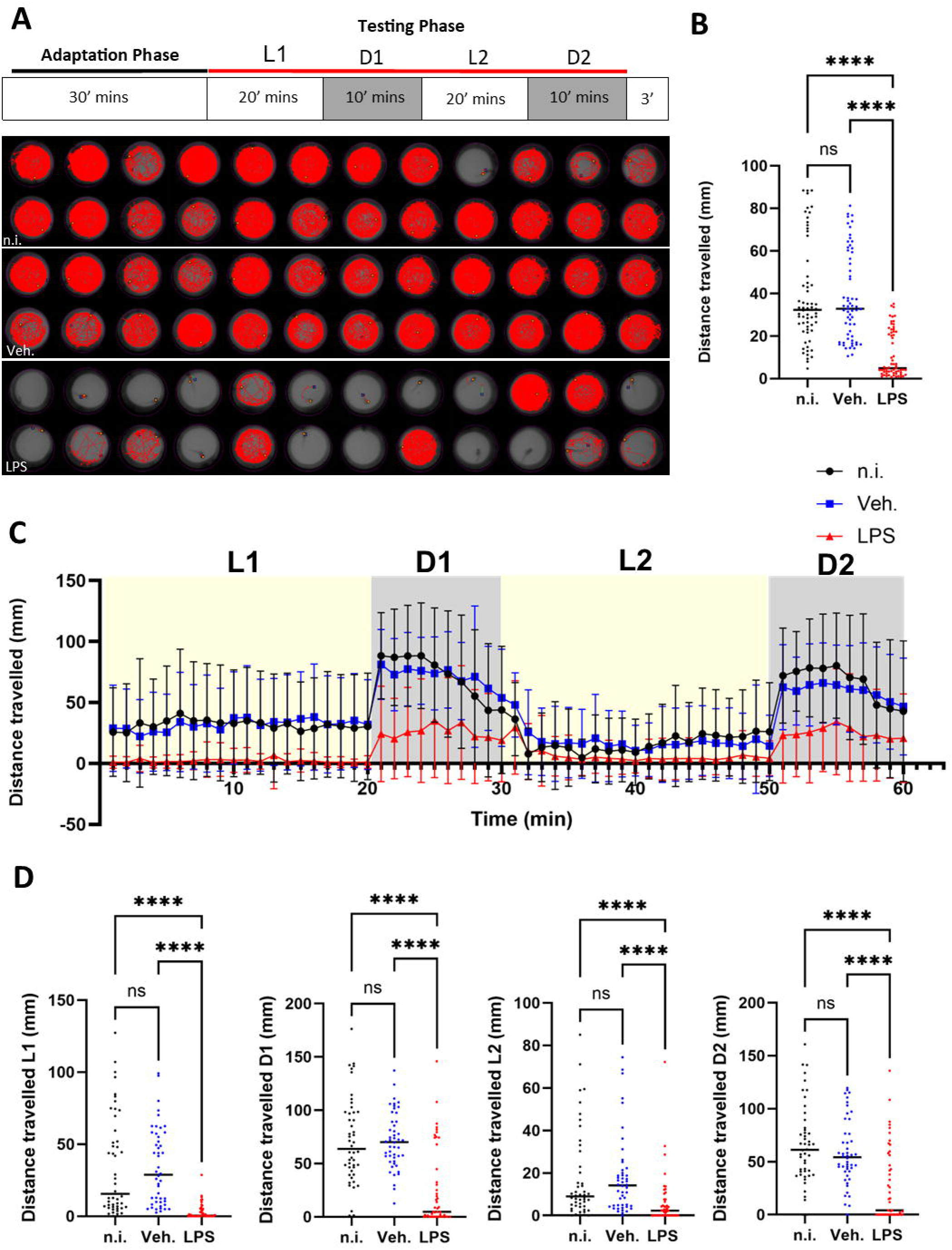
Markedly reduced Visual Motor Response (VMR) of 5 dpf LPS-injected embryos. (**A**) Scheme of the experimental setup, and examples of the movements of of not- (n.i.), vehicle- (Veh), and LPS-injected (LPS), embryos over the 60-minute assay. (**B**) Quantification of the distance travelled by not- (black), vehicle- (blue), and LPS-injected (red) individuals, during the two 20-minute light periods (L1 and L2), shown in yellow, and the two dark periods (D1 and D2), shown in grey. N = 48, for each cohort; (n = 3) (**C**) Quantification of the moves of the both controls (n.i., black, and Veh., blue) and LPS-injected embryos (red), during each of the two light (L1 and L2) and dark (D1 and D2) phases of the VMR assay. All statistical analyses were performed using the Kruskal–Wallis test followed by Dunn’s multiple-comparisons test. **, p < 0.01; ****, p < 0.0001.

Together, these findings indicated that LPS-injection provoked a marked decrease in the locomotor activity of individuals during both the light and dark phases, which, nevertheless, showed responses, albeit limited, to light changes suggesting markedly reduced motor activity.

## Discussion

Patients with SAE present a clinical picture that corresponds to a continuum of symptoms ranging from mild disturbances of awareness and cognition to coma, also including life-long epileptic seizures, delirium events, and memory disorders (Brenet et al., 2020; Moreira Ferreira and Cervantes-Arslanian, 2026; Shankar-Hari et al., 2026). Whilst SAE is a condition that affects millions of people worldwide each year, there is a huge gap between our knowledge of the symptoms and the neurological manifestations of the disease, and our understanding of the mechanisms involved, which remain highly partial at both the cellular and molecular levels, (Tan et al., 2026; Brenet et al., 2020; Shankar-Hari et al., 2026). Moreover, clinical studies on SAE patients have yielded only fragmentary and, at times, contradictory results regarding the pathophysiology of the disease. In particular, although several studies suggested that glutamate excitotoxicity and GABA signalling deficiencies may be key factors in the disease condition, little experimental evidence currently exist (Mazeraud et al., 2020; Tan et al., 2026; Brenet et al., 2020). For example, in good agreement with the latter hypothesis, several studies have clearly indicated that EEG abnormalities observed in patients were proportional to the severity of their condition, supporting the idea that disturbances in the excitatory/inhibitory balance of neural networks are key in the pathophysiology of the disorder (Sonneville et al., 2023; Li et al., 2025; Shankar-Hari et al., 2026). However, the implication of glutamate is conflicting; some experimental studies revealing glutamate accumulation and excitotoxicity, whereas others suggested that enhancing some specific glutamatergic circuits can improve symptoms in SAE rodent models (Li et al., 2025). Aside from glutamate excitotoxicity, GABA signalling deficits, and neuronal network hyperactivation, post-mortem studies of brains of SAE patients have also revealed the presence of enlarged amoeboid and sparsely branched brain µglia/MF, together with an increased number of cells expressing CD68 and other pro-inflammatory markers, i.e., µglia/MF displaying a pro-inflammatory “M1-like” phenotype (Westhoff et al., 2019; Zrzavy et al., 2019; Zhang et al., 2025). Furthermore, a massive rise in NOS2/iNOS activity, implying increased NO production, and therefore oxidative and nitrosative stresses, was detected in these same brains, in both µglia/MF and astrocytes as well as endothelial cells of the brain vessels (Li et al., 2025; Zrzavy et al., 2019; Zhang et al., 2025). Based on these findings, it has been proposed that immune-mediated brain inflammation, nitrosative and oxidant stress, combined with brain vessel leakages, are key elements in the pathophysiology of SAE (Li et al., 2025; Tan et al., 2026; Song and Song, 2025).

The zebrafish embryo SAE model described here displayed several defects and deficits resembling part of those characteristics of the pathophysiology of the disease, and the symptoms observed in patients. Firstly, in agreement with previous data (Philip et al., 2017), the redistribution of neutrophils in LPS challenged individuals, and, particularly, the decreased in the number of these cells in the CHT, combined with the increase in their number close to the LPS injection site; the tail region, but also, far from it, in the head, suggested that the primary immune response, i.e., the recruitment of neutrophils close to the injury site, was followed by a systemic response, leading to the migration of neutrophils throughout the body, including in the head. In addition, this redistribution of neutrophils in LPS-injected individuals was associated with the formation of neutrophil clusters in the tail region, which is another characteristic feature of the activation of this population of innate immune cells.

However, in contrast to the results obtained in rodent sepsis models, our qRT-PCR analysis of the expression levels of RNAs encoding the main pro-inflammatory and regulatory cytokines revealed only a significant overexpression of the RNA encoding the inflammatory cytokine *tnfa* in LPS-injected individuals, and not that of the RNAs encoding the other inflammatory*; il6, cxcl8a and il1b*, and regulatory cytokines; *il10, tgfb3,* and *il4,* analysed (Liu et al., 2022). This expression pattern may be due to the fact that qRT-PCR experiments were carried out with RNA extracted from whole embryos at 2 dpi, after the acute phase of the immune response. However, these data strongly suggested that, as described in other zebrafish sepsis models (Philip et al., 2017; Hsu et al., 2018), endotoxemia causes a systemic immuno-inflammatory response of the embryos (Hsu et al., 2018).

Analysis of LPS-injected Tg[*fli1a*: GFP; *mpeg1*: mcherryF] individuals provided additional evidence supporting that endotoxemia induced a systemic response that affects different tissues and organs, and, of particular interest here, a severe disorganization of the architecture of the vascular system, a key element in the pathophysiology of SAE. In these individuals, the dorsal and caudal vessels, and the orthogonal ones connecting them, but also that of the brain displayed abnormal organization, morphology and diameter, combined with aberrant branching and apparent discontinuities. These data are in good agreement with the hypothesis that the endotoxemia-induced systemic immune and inflammatory responses compromise the integrity of endothelial and/or the maintenance of the vascular architecture, thus associating systemic innate immune and inflammatory responses with vascular dysfunction. Consistent with this interpretation, previous studies using zebrafish larvae have shown that LPS injection causes extensive tissue damage and altered expression of genes encoding vascular junction proteins, including occludins and claudins, leading to vascular abnormalities resembling those detected in the present study (Hsu et al., 2018). Moreover, recent studies identified brain endothelial cells as an important player in the pathophysiology of SAE. In particular, it has been shown that endothelial TREM-1, a cell-surface protein belonging to the immunoglobulin superfamily, which amplifies inflammatory signals initiated by other PRRs, including Toll-like receptors (TLRs), promoted BBB disruption, neuroinflammation and cognitive impairment in septic mice, whereas endothelial-specific TREM-1 deletion preserved barrier integrity (Su et al., 2025). Whilst detailed analyses of blood vessel integrity, vascular endothelial cell deficits, and BBB leakage, are not the focus of the present study, it can be hypothesized that the recruitment of circulating macrophages showing a “M1-like” phenotype at the periphery of blood vessels may reflect endothelial cell damages, possibly leading to vessel leakages, potentially amplifying the inflammatory process through the synthesis and release of ROS, activated matrix-metalloproteases, and other inflammatory mediators into the bloodstream (Zrzavy et al., 2019; Liu et al., 2022; He et al., 2024). However, although the present study confirmed that endotoxemia provokes major disorganization of the architecture of both the body and brain vasculatures, combined with severe defects of the morphology and patterning of almost all vessels, it does not provide evidence for vessel or BBB leakage. 3D reconstruction of the morphology of the blood vessels combined with markers of vessel integrity and BBB leakage will be necessary to confirm these hypotheses.

Importantly, the rise in the number of *mfap4^+^* µglia/MF, in the brain of LPS-injected embryos, and the increase in the number of these cells that express high levels of the RNA encoding the pro-inflammatory cytokine *il1b*, provided first evidence supporting that endotoxemia also provoked a marked inflammation of brain tissues, one of the main features of SAE. Nevertheless, as previously shown, this increase in the expression of *il1b* in a subset of brain µglia/MF only; i.e., a few tens of cells per embryo, was likely too low to be detected by our qRT-PCR analysis of whole-body RNA extracts (Brenet et al., 2024). Interestingly, as previously described in a zebrafish model of Dravet syndrome (DS) epileptic encephalopathy (Brenet et al., 2024), a subset of µglia/MF only overexpressed *il1b* in the brain of LPS-injected individuals, confirmed the existence of at least two distinct populations of these innate immune cells, expressing, or not, this cytokine (Brenet et al., 2024). Interestingly, in LPS-injected individuals, we also noticed that *mfap^+^* cells that express high levels of the *il1b* gene displayed either a branched or amoeboid morphologies, which is partly at odds with the hypothesis that these cells do correspond to “M1-like” activated µglia/MF. Moreover, as *mfap4* is expressed in almost all µglia/MF, the precise identity of these two cell populations could not be established. Similarly, the increase in the number of *mfap4^+^* and *mpeg1^+^* µglia/MF seen in endotoxemia challenged individuals, may have two distinct origins. This rise could be due either to the proliferation of resident µglia/MF or to the infiltration of circulating macrophages. Further immunocytochemical investigations using antibodies recognizing specifically the different µglia/MF subtypes, or single-cell transcriptomic approaches could help identifying these different µglia/MF populations and clarify their origin.

Importantly, 3D confocal image reconstruction, combined with the analysis of the morphology of µglia/MF, as visualized using the Tg[*mpeg1*: mcherryF] transgene, showed that endotoxemia not only provoked an increase in the number of brain µglia/MF, and of those expressing *il1b*, but also caused a marked remodelling of the morphology of these cells. Whereas in control individuals, most *mpeg1^+^* µglia/MF displayed, as previously shown, a branched morphology with cells displaying several long and ramified processes (Brenet et al., 2024), characteristic of “M0-like” “resting” µglia/MF (Ellett et al., 2011), deep morphological changes of these cells were observed in LPS-injected embryos. In these individuals, most µglia/MF displayed a more rounded “amoeboid” morphology, with cells displaying fewer, shorter, and less-branched, processes, a phenotype resembling that of “M1-like” activated µglia/MF. These data further supported the hypothesis that LPS provoked a systemic immuno-inflammatory response, which was followed by a neuroinflammation of brain tissues. Importantly, recent work demonstrated that inflammatory states of µglia/MF can contribute directly to the pathophysiology of SAE. First, complement-dependent elimination of C1q-tagged synapses by these cells was shown to promote synaptic loss and neurocognitive impairment following polymicrobial sepsis, whereas inhibition of C1q or depletion of these cells reduced neuronal injury (Chung et al., 2023). In addition, single-cell analysis recently identified an inflammatory hyperactive µglia/MF population that expresses high levels of *Nlrp3*, *il1b* and *tnfa* in human septic hippocampal tissue, supporting the translational relevance of the µglia/MF inflammatory state observed in LPS-injected individuals (Q.-R. Wu et al., 2026).

In addition to brain neuroinflammation, we also observed that LPS injection induced a marked decrease in the number of GABAergic neurons, but not glutamatergic ones. Because we previously observed that the number of neurons in each of these two populations is roughly the same and, more importantly, remains constant in the optic tectum and cerebellum between 3 and 5 dpf (Brenet et al., 2019), our data suggested that endotoxemia, and the subsequent brain inflammation, induced the specific loss of part of the GABAergic neurons, as was observed in a zebrafish DS model (Brenet et al., 2019). Actually, although it is known that glutamate can cause excitotoxic injury, affecting both glutamatergic and GABAergic neurons, it has been shown that some GABAergic interneurons, particularly parvalbumin-positive (PV⁺) interneurons, are specifically vulnerable to excitotoxicity in some contexts (Weiss et al., 1990; Moga et al., 2002; Leitch, 2024). Thus, the reduction in GABAergic neurons in LPS-injected embryos might result, at least in part, from glutamatergic-mediated excitotoxicity, leading to excessive Ca^2+^ influx, oxidative/mitochondrial stress and ultimately neuronal dysfunction and death (Neves et al., 2023; Maiorov et al., 2024). Further researches are needed to confirm these hypotheses and identify the of GABAergic neurons, which are particularly vulnerable following endotoxemia-induced brain neuro-inflammation.

The increase in the number of “high intensity” calcium uptake events (CUEs), which are defined by an ΔF/F_0_ > 0.04 value (Brenet et al., 2019), in the brain of LPS-injected embryos, strongly suggested neuronal hyperactivity, and ictal-like seizure events, as was previously observed in a zebrafish DS model (Brenet et al., 2019). Indeed, many studies, including our own data, demonstrated a strong correlation between CUEs and the electrical activity of neural networks, as revealed by EEGs (Brenet et al., 2020). Our findings therefore suggested that LPS-induced neuroinflammation in zebrafish embryos provoked a partial loss of GABAergic neurons, leading to disruption of the excitatory/inhibitory neuronal network homeostasis, increased activity of neuronal networks, and thus seizure-like events. Importantly, EEG abnormalities are frequently observed in SAE patients, reflecting altered cerebral function, and epileptiform activity are also observed in a subset of them, further supporting the relevance of our data (Sonneville et al., 2023).

The markedly reduced, albeit not fully abolished, locomotor activity revealed by the VMR assay suggested severe dysfunction, but not generalized deficit of the neuromotor circuitry, or a complete absence of sensory-motor response. On the one hand, it can be hypothesized that LPS-induced neuroinflammation and remodelling of GABAergic networks provoked a reduced neuronal response to visual stimuli, resulting in a decreased motor activity of embryos during all four phases of the VMR assay. However, the limited, albeit significant, locomotor response of LPS-injected individuals following the two dark phase transitions, showed that the VMR was not fully abolished, possibly reflecting either compensatory network activity, or a mere consequence of a reduced neuromuscular response. Alternatively, the altered VMR of LPS-injected embryos can also be the consequence of reduced muscular activity due to systemic sickness and/or altered energy availability. Therefore, our findings did not establish a causal relationship between the observed deficits of the neuronal networks and the neuronal alteration of the VMR, and future experiments combining real-time Ca²⁺ imaging with pharmacological and/or genetic modulation of GABAergic and glutamatergic signalling, alongside behavioural analyses, and will be necessary to confirm these hypotheses.

In this study, we established and characterized a zebrafish embryo model of sepsis/SAE, which relies upon LPS-injection and displays several defects resembling those characterizing the pathophysiology of the disorder, but also, albeit partly, the symptoms observed in patients. Importantly, this model reflects a key element in the pathophysiology of SAEs; i.e., the transition from the systemic immuno-inflammatory response to, sepsis to neuroinflammation of the brain tissues and the hyperactivation of its neural networks, making it a simple, powerful and versatile tool, for gaining a better understanding of the pathophysiology of SAE and the mechanisms involved, but also a multi-phenotype platform enabling therapeutic screening to identify drugs capable reducing or even alleviating the symptoms of SAE.

## Legends to figures

**Supplementary Figure S1.** Experimental setup used to generate the LPS-induced endotoxemia model in zebrafish embryos. Zebrafish embryos were injected with LPS (0.5 mg/mL; 2 nL per larva) into the caudal vein at 3 dpf. Following a 48-hour post-injection period, phenotypic analyses were performed at 5 dpf, corresponding to 2 days post-injection (dpi). These analyses included confocal imaging using several transgenic lines expressing different fluorescent marker proteins, qRT-PCR analysis of cytokine expression, calcium imaging of neuronal activity, and behavioral analysis using the visual motor response (VMR) assay.

**Supplementary Figure S2.** Disorganization of the cerebral vascular in 5 dpf Tg(*fli1a*: GFP) LPS-injected zebrafish embryos. (**A**) Schematic representation of the larval zebrafish brain, indicating the region of interest highlighted in **B**. (**B**) Representative confocal brain sections of 5 dpf larvae, showing the cerebral vascular network in not-(n.i.), vehicle- (Veh.), and LPS-injected (LPS) individuals. Scale bar = 20 µm.

**Supplementary Video S1**. Time-lapse confocal imaging showing a representative 85-seconds long high intensity CUE in a 5 dpf Tg[*HuC*: GCaMP5G] LPS-injected embryo, and the subsequent dynamic activation of different populations of neurons in the optic tectum and the cerebellum, resembling a seizure-like event.

## Materials and Methods

### Zebrafish husbandry, maintenance and transgenic lines

Wild-type AB and transgenic zebrafish (*Danio rerio*) lines were maintained according to standard laboratory procedures^67^. Embryos were obtained by natural group spawning and maintained in E3 embryo medium at 28.5 °C. When needed, 0.003% (w/v) 1-phenyl-2-thiourea (PTU; Sigma-Aldrich; P7629-100G) was added at 1 day post-fertilization (dpf) to inhibit pigmentation and facilitate live imaging. Only the fertilised individuals were collected and 4- to 16-cell embryos were sorted again at 2 hpf. In addition, 3 dpf embryos displaying any abnormality were discarded prior to LPS-injection. The following transgenic lines were used: Tg[*mpeg1*: mCherryF]^68^; Tg[*mpx:* GFP]^69^; Tg[*il1b*: GFP] ; Tg[*mfap4:* mCherry]^41,70^; Tg[*fli1a*: GFP]^40^; Tg[*V-Glut2a:* DsRed*; Gad1b*: GFP]^71^; and Tg[*HuC:* GCaMP5G]^72^. All the animal experiments described were conducted at the French National Institute of Health and Medical Research (INSERM), UMR 1141, in Paris, in compliance with European Union guidelines for the handling of laboratory animals (http://ec.europa.eu/environment/chemicals/lab_animals/home_en.htm). All experiments were approved by the Direction Départementale de la Protection des Populations de Paris and the French Animal Ethics Committee under reference No. 2012-15/676-0069.

### Caudal-vein microinjection of lipopolysaccharide

Lipopolysaccharide (LPS) (LPS-B5 from *E. coli* O55:B5; *Invivo*Gen-tlrl-b5lps) was dissolved in sterile 1X Danieau’s injection buffer to a working concentration of 0.5 mg/ml, a concentration determined according to both the existing literature and previous data obtained in our laboratory. All solutions were freshly prepared and maintained on ice during the injection procedure. For microinjection experiments, 3 dpf embryos were anaesthetized in 0.016% (w/v) tricaine methane sulfonate (MS-222, Sigma Aldrich) and positioned laterally in injection mould cups containing 1.5% low-melting agarose/E3 medium. Glass capillary needles (Harvard Apparatus 30-0020) were prepared using a Narishige PC-100 needle puller, and injections were performed using a FemtoJet 4i Microinjector (Eppendorf). In each embryo a volume of 2 nl was injected into the caudal vein of 3 dpf individuals, which were then transferred to a Petri dish containing E3 medium and maintained at 28.5 °C. All embryos exhibiting unsuccessful or extravascular injection, extensive leakage, or visible tissue damages were discarded. For each experiment, 15 embryos were injected per experimental group, and all experiments were replicated independently three to five times.

### Confocal imaging of embryos

All embryos were imaged at 5 dpf, corresponding to 2 dpi, and, unless otherwise stated, imaging analyses were performed on (N = 15) independent embryos per group, and three to five independent groups (n = 3) were analysed per experiment. For confocal imaging of embryos, individuals were anaesthetised by immersion in either 0.016% (w/v) tricaine methanesulfonate alone, or a mixture of tricaine, MS-222 (Sigma Aldrich), and pancuronium bromide 0.3 mg/ml, (Sigma-Aldrich), for classic and calcium confocal imaging, respectively. All embryos were embedded in 1.2% low-melting agarose in E3 medium, also containing either tricaine or tricaine and Pancuronium at the same concentrations, mounted in glass-bottom dish ibidi µ-Dish 35mm, and positioned either dorsally or laterally, to image coronal or longitudinal sections, respectively.

### Confocal imaging

Confocal imaging was performed using a Zeiss LSM 880 Confocal microscope equipped with a WPApo 20x/1.0 immersion objective. The GFP reporter protein was visualized by using the 488-nm laser line, and DsRed/mCherry/mCherryF reportor were detected using the 561-nm laser line. Laser power, detector gain, offset, pinhole and scanning settings were kept constant across all experimental groups within the same experiment. Brightness and contrast were adjusted uniformly across representative images for visualization only. All quantitative analyses were performed using the original, unprocessed three-dimensional image datasets.

### Image processing and quantitative analysis

Image processing was performed using the Fiji (ImageJ) software. Quantitative three-dimensional image analyses were performed using Imaris versions 10.3 and 11.1.0 (Oxford Instruments). Depending on the experiment and cell population studied, fluorescent cells or structures were analysed using the Imaris Spots, Surfaces or Filaments modules. Detection parameters were optimized using representative control images and then kept unchanged across all treatment groups within the same experiment. Numerical measurements generated in Imaris were exported for statistical analysis using GraphPad Prism version 11.0.0. Neutrophils and *mpeg1^+^* cells were counted using the Imaris software, and the values generated were exported and analysed statistically with GraphPad Prism version 11.0.0. For 3D analysis of the morphology of *mpeg1^+^* cells, individual cells were reconstructed in three dimensions using the Surface and Filament modules of the Imaris software, allowing measurements of cell sphericity, number of filament processes, and total filament length. For each condition, N =15, n =3 was analysed.

### Calcium imaging of neuronal activity

Confocal imaging of CUEs in Tg(*HuC*: GCaMP5G) embryos was used to visualize neuronal network activity. Fluorescence intensity was measured in defined regions of interest (ROIs), and relative changes in fluorescence intensity were calculated as ΔF/F₀ = (F − F₀)/F₀, where F is the fluorescence intensity at each time point, and F₀ is the baseline fluorescence intensity. CUEs exceeding the ΔF/F₀ threshold of 0.04 were analysed and quantified to assess their frequency and amplitude. For each condition, recordings from N = 15 individuals, n = 3 experiments were analysed.

### Statistics

All statistical analyses were performed using GraphPad Prism version 11.0.0, and comparisons among experimental groups were done using the non-parametric Kruskal–Wallis test followed by Dunn’s multiple-comparisons test. Differences showing p values < 0.05 were considered statistically significant.

### Analysis of the vascular morphology

Vascular structures were reconstructed using the Filaments and Surfaces modules of the Imaris software. Vessel straightness was calculated as the Euclidean distance between segment endpoints divided by traced segment length. Vessel diameter and segment length were determined using vascular measurements obtained for each larvae of the Imaris software. Data were then exported to GraphPad Prism version 11.0.0 and analysed using the Kruskal-Wallis test followed by Dunn’s multiple-comparisons test.

### RNA isolation, qRT-PCR and gene expression heatmap

For RNA isolation, samples of 30 embryos were homogenized using a syringe equipped with a 26G needle, and the RNA XS Plus kit (Macherey-Nagel, Düren, Germany). Following quantification with a Nanodrop 2000 (ThermoScientific), Waltham, MA, USA), and integrity assessment using a TapeStation system (Agilent Technologies), RNA samples (1 µg) with an RNA Integrity Number (RIN) > 8 were reverse transcribed into cDNAs using the iScript cDNA Synthesis Kit (Bio-Rad, Hercules, CA, USA), and qRT-PCR was performed using the iQ SYBR Green Supermix (Bio-Rad, Hercules, CA, USA). For each condition, 10 independent samples were analysed. Two candidate reference genes, *rpl13a* and *eef1a1l1*, were initially used. Due to inconsistent expression of *rpl13a* across experimental groups, only *eef1a1l1* was retained for normalization of target gene expression. The primers (Eurofins Genomics, Ebersberg, Germany) used are listed below. Hierarchical clustering showing similarities in gene expression profiles across experimental groups was visualized as an expression heatmap generated by the Heatmapper2 software (Kernick et al., 2025).

### Primers used in this study

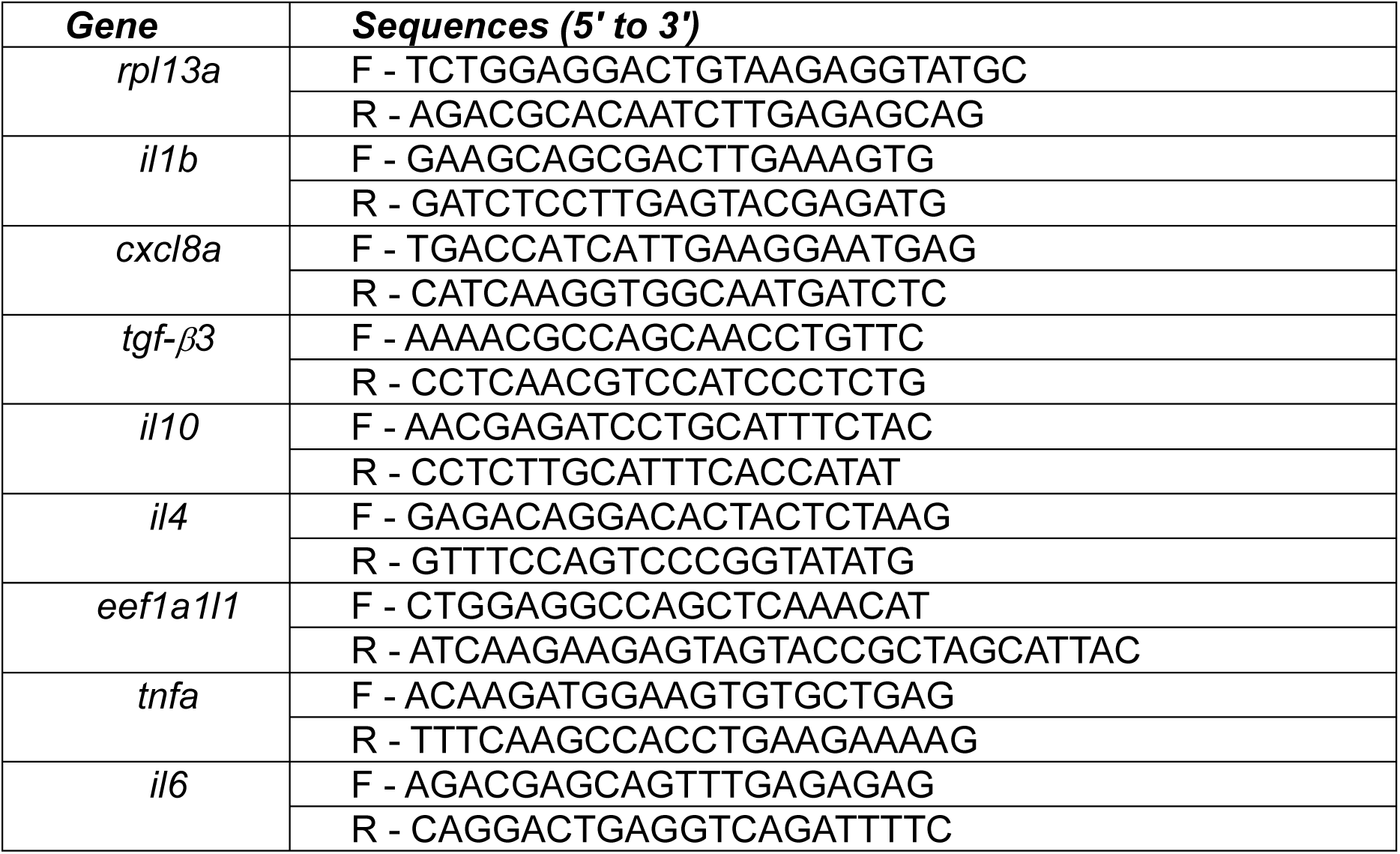

### Visual motor response behaviour analysis

For the VMR assays, embryos were placed individually into the wells of 96-well plates containing E3 medium, which were then inserted into a ZebraBox automate tracking system (ViewPoint Life Sciences, Lyon, France), and the locomotor activity of each individual was recorded using an automated video tracking system under infrared illumination. During the VMR test, following a 30-minute acclimatisation period in light, the movements of each embryo were recorded during two successive phases, each comprising a 20-minute period of full light (L1 and L2) followed by a 10-minute period of complete darkness (D1 and D2), using the ZebraLab software.

## CRediT authorship contribution statement

**Divya Balakrishnan:** Investigation, Writing – original draft, Writing – review & editing, Conceptualization, Methodology, Formal analysis, Data curation, Visualization. **Michaël Demarque:** Writing – review & editing. **Jean-Pierre Levraud:** Writing – review & editing. **Nadia Soussi-Yanicostas:** Writing – review & editing, Supervision, Conceptualization, Resources, Funding acquisition, Project administration. **Constantin Yanicostas:** Writing – review & editing, Supervision, Conceptualization, Resources, Funding acquisition.

## Consent for publication

Not applicable.

## Ethics approval

All animal experiments were conducted at the French National Institute of Health and Medical Research (INSERM), UMR 1141, Paris, France, in accordance with European Directive 2010/63/EU on the protection of animals used for scientific purposes. All experimental procedures were approved by the Direction Départementale de la Protection des Populations de Paris and the French Animal Ethics Committee (approval reference No. 2012-15/676-0069).

## Ethics declaration

## Animal subjects

This study was conducted in accordance with European Directive 2010/63/EU and is reported in accordance with the ARRIVE (Animal Research: Reporting of *In Vivo* Experiments) guidelines.

## Appendix A. Supplementary data

Supplementary data associated with this article include supplementary figures and videos.

## Acknowledgments

We are grateful to the members of the PRAETORIAN Network for their helpful discussions and suggestions throughout this work. We also thank Dr. Germán Sumbre for providing us with the Tg[*VGlut2a*: DsRed; *Gad1b*: GFP] double transgenic line, and Dr. Christine Rampon for the Tg[*mpx*: GFP] transgenic line. We also thank Kelly Komali Madina, Sarah Mendez, and Loane Ratel for their technical support, helpful suggestions, and assistance throughout this work.

## Data availability

The data supporting the findings of this study are available upon request.

