## Supplementary figures and images for "Brain neuroinflammation is associated with a reduction in GABAergic neurons and neuronal hyperactivity in a zebrafish model of sepsis-associated encephalopathy"

### Supplementary 1

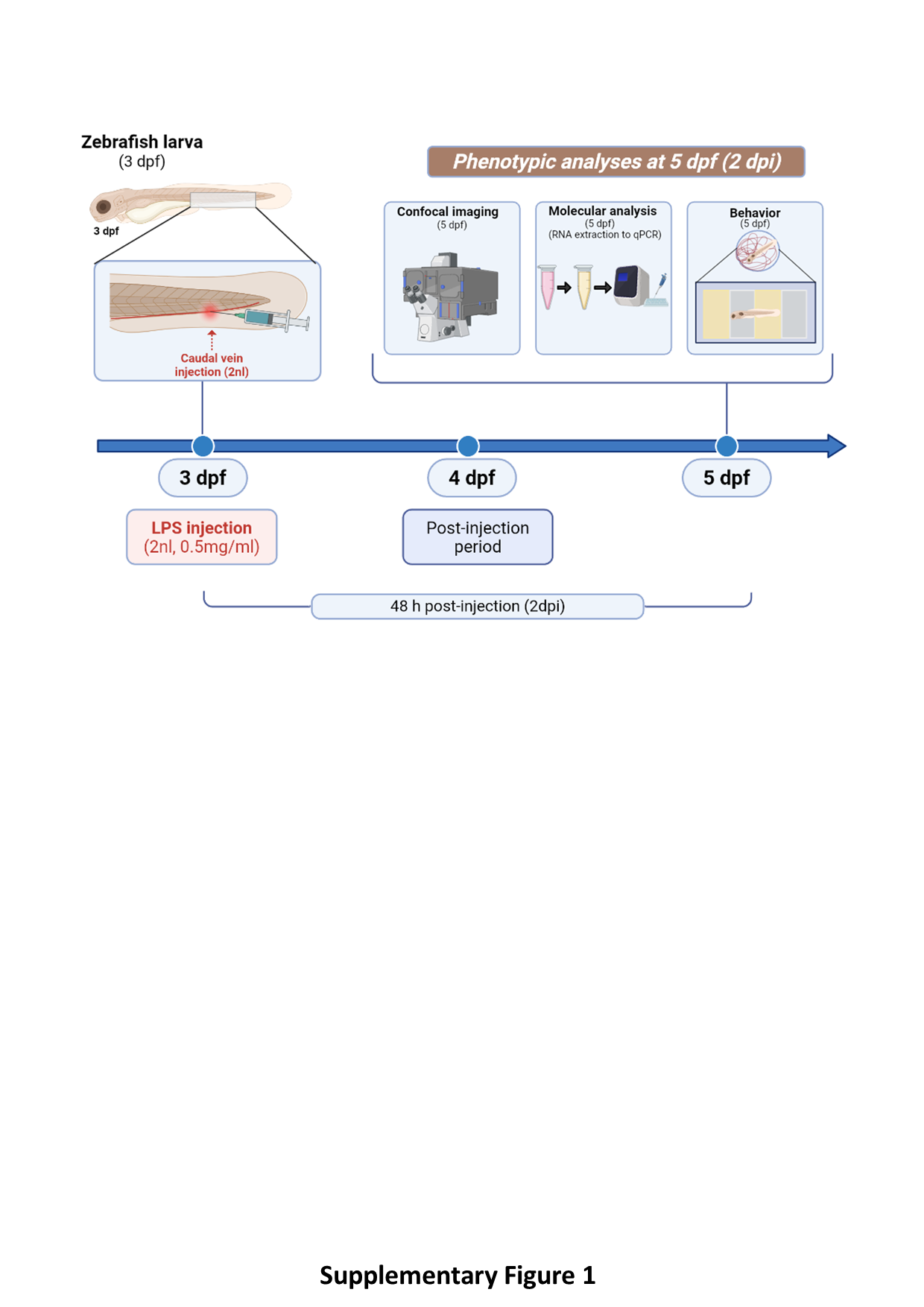
